# Lead (Pb) exposure causes root epidermal-specific twisting associated with microtubule orientation

**DOI:** 10.64898/2026.12.08.772382

**Authors:** Julia Zheku, Scottie Mello, Olivia S. Hazelwood, Grace Delpit, Erin E. Sparks, Norman B. Best, M. Arif Ashraf

**Affiliations:** Department of Botany, University of British Columbia, Vancouver, BC, Canada; Department of Biology, Howard University, Washington, DC, USA; Division of Plant Science and Technology and Bond Life Sciences Center; University of Missouri; Columbia, Missouri, USA; Donald Danforth Plant Science Center; St. Louis, Missouri, USA; Division of Biological Sciences, Interdisciplinary Plant Group, and Missouri Maize Center; University of Missouri; Columbia, Missouri, USA; USDA-ARS; Plant Genetics Research Unit; Columbia, Missouri, USA

**Keywords:** Root, epidermis, microtubule, toxic metal, adaptive response

## Abstract

Plants are continuously exposed to changing environments, which must be interpreted and integrated into plant responses. Plant roots, which function to absorb water and nutrients from the soil, are also exposed to toxic metals along with essential minerals. To date, the roots’ adaptive response to toxic metal has not been reported, although the roots are exposed to distinct toxic metals for a wide range of concentrations throughout plant evolution. In this study, we demonstrated that the model plant *Arabidopsis thaliana* and the crop plant *Zea mays* roots twist towards the right-handed direction in presence of toxic metal, lead (Pb), as an adaptive response. The right-handed root twisting is a cell-type specific response of root epidermal, not inner, layers in both species. Furthermore, the microtubule, as well as cellulose microfibril, orientation in the epidermis of *Arabidopsis thaliana* is angular. This study highlights the multi-scale (cytoskeleton to cell to tissue) twisting as an adaptive response to Pb.

**Significance Statement:** Plants’ response to universal stimuli, such as light, gravity, and water are known as phototropism, gravitropism, and hydrotropism, respectively. Throughout the evolution and adaptation of land plants, roots are consistently exposed to non-biodegradable toxic metals. Till date, plant roots’ adaptive response to toxic metal is unknown. In this study, we reported the helical growth of root in presence of toxic metal, Lead (Pb) as an adaptive response. This adaptive response suggests “metallotropism”, where the right-handed root twisting is mediated by microtubule orientation in epidermal cell layers. The discovery sheds light on the origin of chirality in multicellular organisms beyond plants.

## Introduction

Chirality is a fundamental phenomenon among organisms, including snail (1, 2), frog (2), Drosophila (3–5), *Helicobacter pylori* (*6*), *C. elegans* (7, 8), narwal (9), snake (10), plant (11), and humans (12). Much of our understanding of chirality comes from model organisms (Drosophila, snail, frog, plants), where it is easy to track genetic, cellular, and molecular aspects. Using genetically trackable model organisms, it has been discovered that myosin in Drosophila (3, 4), formin in snails and frogs (2), and tubulin in plants (11) are involved in establishing and maintaining chirality. Among these model organisms, *Arabidopsis thaliana* stands out for its vast number of mutants, either right or left-handed growth phenotypes where mutations primarily occur in tubulin (either alpha or beta subunit) genes. Surprisingly, a single amino acid change in a tubulin gene can cause right- or left-handedness in both roots and leaves (11, 13–16). Ecologically, twining plants are found in different parts of the world and a predominant right-handed helical growth is observed, which is independent of the surrounding environment (17). These observations indicate a genetically encoded handedness manifested at different stages of the life cycle during plant development (11, 18–20). As such, compared to any other organisms, plants provide an excellent system to study handedness from molecular, cellular, mechanical, and mathematical perspectives (11, 21, 22).

In plants, the root acts as a versatile and adaptive organ. Roots maintain a constant interaction with the surrounding soil environment to absorb water and nutrients as well as provide anchorage of the above ground tissues (23, 24). As a result, primary root elongation, gravitropic response, and maintaining root hairs are fundamentally important for soil exploration (25–27). During these fundamental processes, plant roots experience change in soil temperature, water scarcity, and presence of toxic metals (25, 28–31). To survive the constant stress conditions, plant roots evolved enormous plasticity, such as faster gravitropic response in the land plants, recovery from abiotic stresses, waving, coiling and skewing (25, 26, 32). Interestingly, the plasticity during adverse conditions and recovery relies on cellular responses (25–27).

Among abiotic stresses, toxic metal contamination in our environment is one of the most critical, and will continue to get worse in the future. Toxic metals, including chromium (Cr), cadmium (Cd), lead (Pb), cesium (Cs), and arsenic (As), are not only contaminants for soil, but also taken up by plants and eventually, incorporated into our food chain (33, 34). A recent survey suggested that 14 to 17% of agricultural land is contaminated by toxic metals across the world and this contamination eventually affects one third of the world’s population (34). Toxic metal contamination is very problematic, due to many toxic metals chemical similarity to essential minerals (29, 30). For example, As utilizes phosphate transporters (35) and Cs takes advantage of potassium transporters (36) due to their chemical similarity. The iron and manganese transporter, IRON-REGULATED TRANSPORTER1 (IRT1), can also transport Cd and Pb due to its broad substrate non-specificity (37–39). Once these toxic metals find their way inside the root, they alter the cellular response and consequently affects root growth. For instance, As inhibits root growth by inhibiting polarized auxin transporter’s protein trafficking (29), Cs inhibits primary root elongation by inhibiting both cell division and elongation (30), Cr and As increase root hair density by reducing the epidermal cell elongation (40), and Pb disrupts root’s gravitropic response by altering spatial-auxin distribution (31). To mitigate the toxic metal contamination and utilize bioremediation approaches, an understanding is required of how these metals affect plant growth, development, and their adaptation to toxic environments.

In this study, we investigated the root’s adaptive response and observed right-handed twisting (a form of chirality) to the toxic metal Pb. Live cell imaging, quantitative cell biology, and genetic approaches allowed us to identify that Pb-induced right-handed root twisting is caused solely by the twisting of the outermost epidermal cell layer. Furthermore, the microtubule orientation is altered in the epidermal cell layer due to Pb toxicity. Altogether, we identified the root’s adaptive response to the toxic metal Pb from the organ (root) to cell type (epidermis) to cytoskeleton (microtubule).

## Results

### Lead (Pb) causes primary root twisting in Arabidopsis

Toxic metal, Lead (Pb) causes primary root growth inhibition in a concentration and time dependent manner (31). Previous studies showed that 100µm Pb inhibits Arabidopsis primary root growth (31, 41). The lead (Pb)-induced primary root growth inhibition happens due to an alteration of cell cycle machineries in the root meristematic regions or also described as actively dividing regions (31). Arabidopsis seedlings grown on Pb containing media showed a right-handed root twisting phenotype (Figure 1A; Supplemental Movie 1). We further tested the primary root twisting by transferring 3-days-old Arabidopsis seedlings onto control and 100µm Pb containing plates; and observed for 5 days after the transfer (Figure 1A; Supplemental Movie 1). We imaged the plates from the back of the agar and as a result, right- and left-handedness was defined based on the imaged pictures of plates. Similarly, the primary root angle was considered positive and negative for right- and left-handedness, respectively (Figure 1B). The quantification of primary root angle suggests that right-handed twisting starts within the day 1 of transfer and continues until day 5 (Figure 1C). More importantly, the right-handed twisted phenotype of roots became more prominent over the longer incubation time in presence of 100µm Pb (Figure 1C). Additionally, we measured the primary root growth over a 5 days period and found that lead (Pb) inhibits primary root growth (Figure 1D). Furthermore, we tested the possibility of the influence of light in right-handed root twisting (42) and performed the experiment in dark conditions (Supplemental Figure 1A). The etiolated seedlings have elongated hypocotyl, which indicates the dark grown conditions (Supplemental Figure 1A). But, we observed a clear Pb-induced right-handed root twisting phenotype in absence of light (Supplemental Figure 1B). Altogether, the experiment suggests that Pb-induced right-handed root twisting is a light-independent phenomenon.

**Figure 1.**
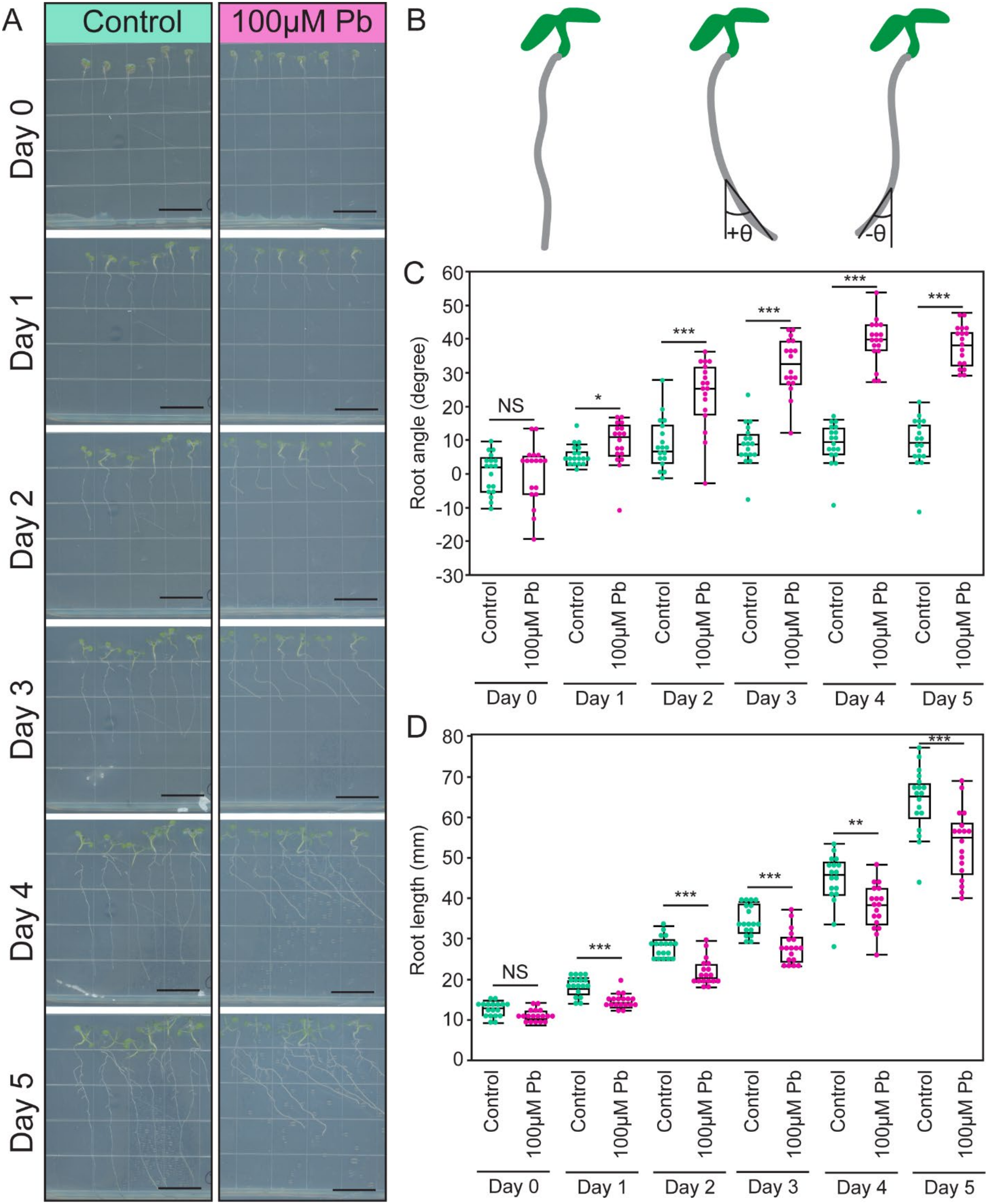
Lead (Pb) causes primary root twisting in Arabidopsis. (A) 3-days-old Arabidopsis seedlings were transferred to control (without Pb) and 100µm Pb. The day of seedling transfer is considered as Day 0 and observed for consecutive 5 days (Day 1 Day 5) for primary root angle and root length. Scale bar = 10mm. (B) Representative model for root angle quantification. The images are captured from the bottom of the Arabidopsis seedlings and agar plates. Root twisting towards the right and left-handed direction is considered as positive and negative angles, respectively. (C) Quantification of root angle (degree) measured from (A) based on the representative model in (B). (D) Quantification of primary root length measured from (A). Each dot in (C) and (D) indicates individual seedlings observed for experiments and quantification. Box plots show median values (center line), 25th to 75th interquartile range (box) and 1.5*interquartile range (whiskers) Asterisks represent the statistical significance between the means for each treatment. NS (not significant), *P < 0.05, **P < 0.01, and ***P < 0.001.

### Lead (Pb)-induced primary root twisting is reversible during a recovery period

The right-handed root twisting was consistent in presence of constant 100µm Pb in the media. We questioned whether the right-handed root twisting is reversible. To test this, 3-days-old Arabidopsis seedlings were transferred to control or 100µm Pb containing plates (highlighted as “pre-stress”) and incubated for 2 days (referred as “post-stress”) (Figure 2A). We observed primary root growth inhibition (Figure 2B) and right-handed root twisting (Figure 2C) with Pb treatment. These seedlings were transferred from both control and 100µm Pb to control plates to recover (mentioned as “pre-recovery”). As seedlings were transferred to a fresh plate for recovery, the twisted roots became straight during “pre-recovery” and incubated for 2 days (highlighted as “post-recovery”). Interestingly, the primary root growth inhibition was still observed during post-recovery demonstrating the effect on root length from Pb stress (Figure 2A, B). Interestingly, the right-handed root skeweness phenotype is completely absent after the recovery indicating a transient physiological plasticity response (Figure 2A, C).

**Figure 2:**
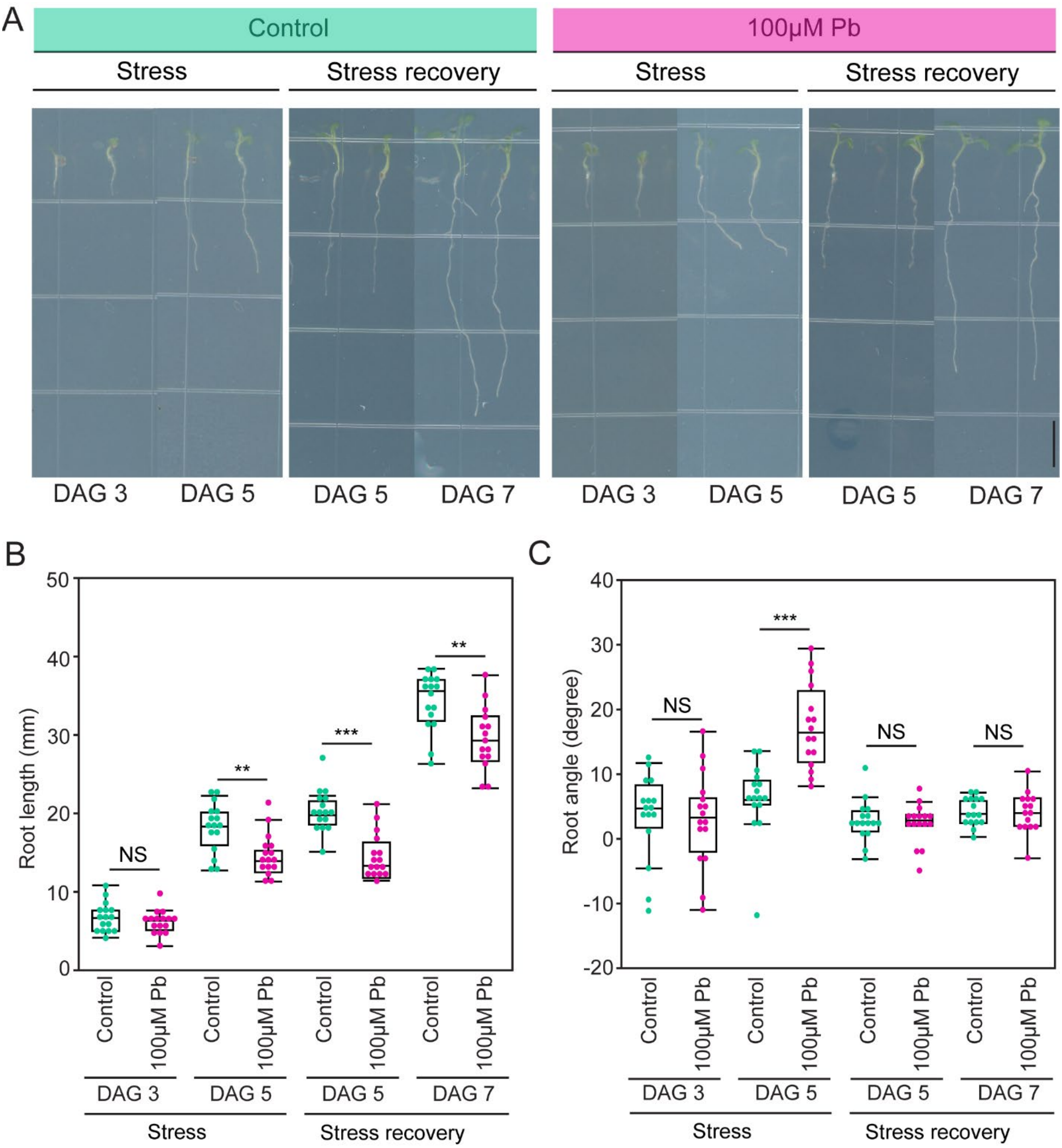
Lead (Pb)-induced primary root twisting is reversible during recovery period. (A) 3-days-old (DAG 3) Arabidopsis seedlings were transferred to control (without Pb) and 100µm Pb. After two days (DAG 3 - DAG 5) of incubation, seedlings were transferred to control plates and incubated for two days (DAG 3 - DAG 5) for recovery. Scale bar = 10mm. (B) Quantification of root length from (A). (C) Quantification of root angle based on the representative model in Figure 1B from (A). Each dot in (B) and (C) indicates individual seedlings observed for experiments and quantification. Box plots show median values (center line), 25th to 75th interquartile range (box) and 1.5*interquartile range (whiskers). Asterisks represent the statistical significance between the means for each treatment. NS (not significant), *P < 0.05, **P < 0.01, and ***P < 0.001.

### Lead (Pb)-induced root twisting is an elastic response

The reversible root-twisting phenotype during Pb stress recovery indicates that it is an elastic response. To test this possibility, we performed a split plate assay, where the top half of the plate (where seedlings are initially plated) contains different media than the bottom half. More importantly, the experimental set up in the split plate assay simulates the soil environment, where the root is not constantly in contact with the toxic metal, rather it goes through different phases of toxicity. As a negative control, 4-days-old Arabidopsis seedlings were transferred to plates that had control media in the top and bottom half of the plates to test if the cut in the media affected root growth. The primary root growth direction remained straight over a 4-days period (Figure 3). In contrast, when 4-days-old Arabidopsis seedlings were transferred to the top half of the plates without Pb and allowed to grow into the bottom half of the plate which contains Pb, we observed a consistent right-handed root twisting as soon as it starts growing into the Pb-containing media (Figure 3, Supplemental Figure 2, and Supplemental Movie 2). To test if this phenomenon happens under any toxic metal, we replaced the bottom half of the plate with As-containing media. In this case, when roots grow into the As-containing half, we only observe a reduction in primary root growth, but there is no visible root twisting observed (Figure 3) (29, 43). This experiment clearly suggests that Pb-induced right-handed root twisting is an elastic response that is specific to the toxic metal Pb.

**Figure 3:**
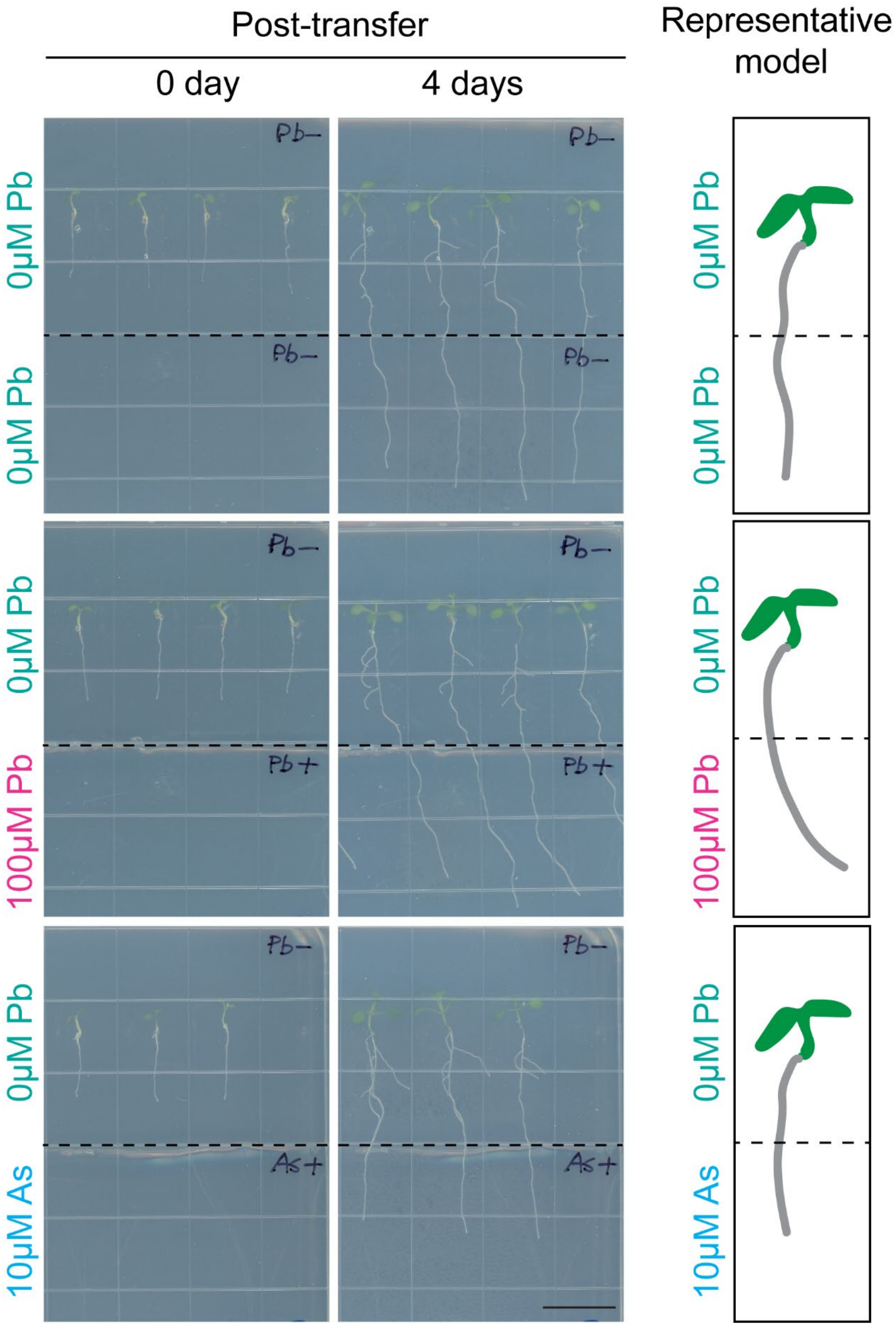
Lead (Pb)-induced root twisting is an adaptive response of root. 4-days-old seedlings of Arabidopsis seedlings were transferred to plates, where the top half of the vertical agar plate contains media without toxic metal and the bottom part simulates the control (top panel), Pb (middle panel), and As (bottom panel). Arabidopsis seedlings were transferred to the top part of the plate and observed for 4 days while it grew towards the bottom part of the plate (Control - top panel, Pb - middle panel, and As - bottom panel). Scale bar = 10mm. Representative model diagrams from the corresponding observations are demonstrated on the right hand panel.

### Lead (Pb) causes cell type specific twisting in the root

The root tissue consists of multiple cell layers in cylindrical fashion along the radial axis. Going from the peripheral to the core these layers are the epidermis, cortex, endodermis, and stele cells (44). The questions that arise are whether all of these cell layers are twisting or if a single cell layer influences the right-handed twisting more than other layers. To answer these questions, we imaged the control and Pb-treated root after 2 days of incubation, because the root twisting is visible at macroscopic level by that time. Interestingly, we found that the epidermal cell file is twisted after Pb treatment, while the control root has parallel epidermal cell files in the longitudinal direction (Figure 4A, Supplemental Figure 3). In contrast, we did not observe any twisted cell files for stele, endodermis, or cortical cell layers. We quantified the angle of epidermal and stele cells and measured the deviation from the longitudinal root axis. The quantification showed that Pb-treatment causes twisting only in the epidermal cell layer of Arabidopsis (Figure 4B). Furthermore, we tested the dark grown root, in absence and presence of Pb, and found that the epidermal cell layer is twisting as well (Supplemental Figure 4).

**Figure 4:**
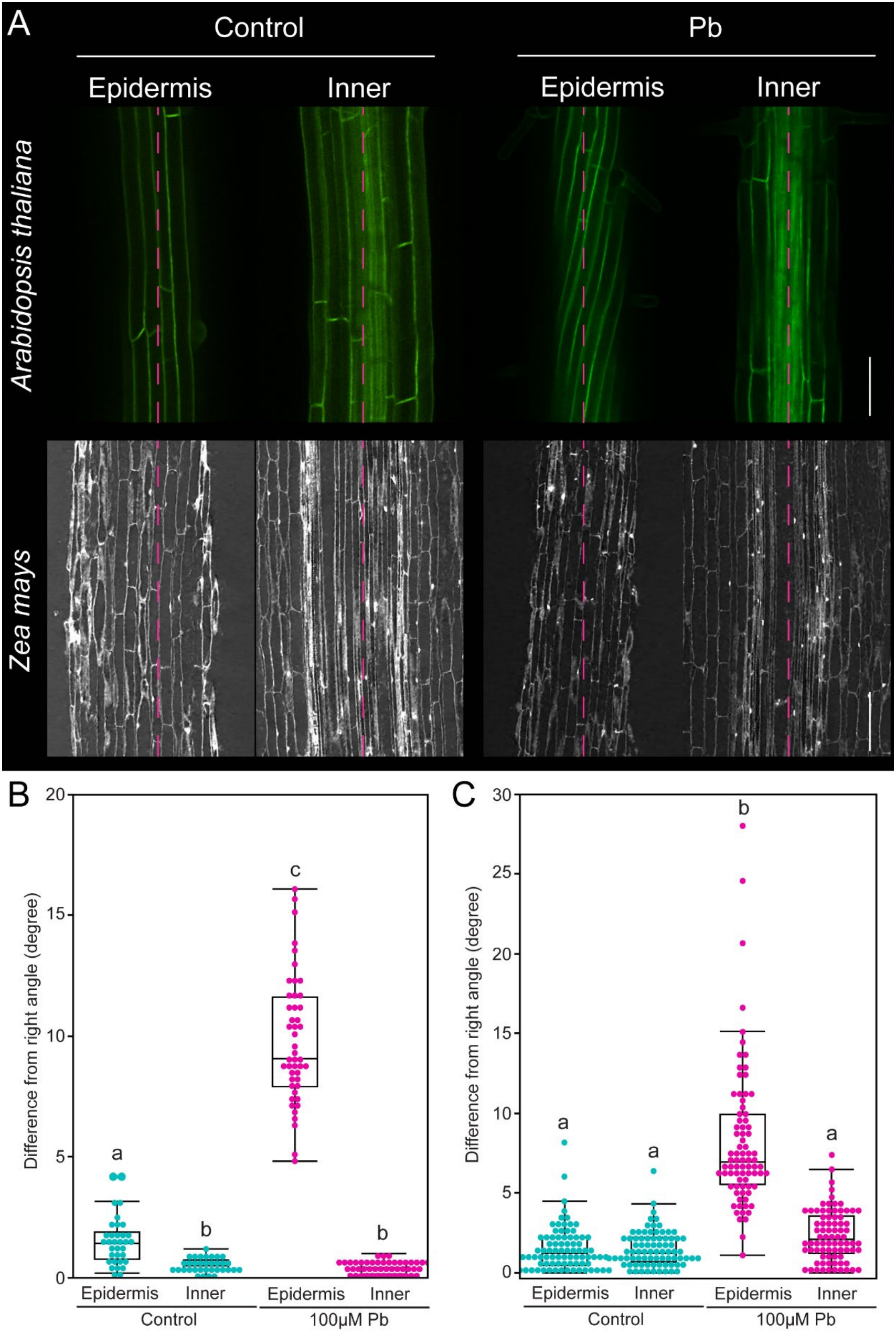
Lead (Pb) causes cell type specific twisting in the root. (A) 3-days-old Arabidopsis LTI6b-GFP seedlings were transferred to control (without Pb) and 100µm Pb. Seedlings were incubated for 2 days and imaged using the confocal microscope. The epidermal and inner cell files of LTI6b-GFP were highlighted in control and 100µm Pb conditions. Scale bar = 100µm. Maize seedlings were treated with 100µm Pb. for 2 days. (B) The cell file angle of Arabidopsis from (A). (C) The cell file angle of maize from (A). Box plots show median values (center line), 25th to 75th interquartile range (box) and 1.5*interquartile range (whiskers). Statistical test is performed based on Tukey’s Honest test. Groups labeled with the same letter are not statistically different from each other (alpha = 0.05).

We further questioned whether this response was specific to Arabidopsis. To test this question, we utilized maize root, which is a thicker root system with additional cortical cell layers (45), but contains only one epidermal cell file like Arabidopsis root. Compared to Arabidopsis root, the maize root is thicker in size and it is almost impossible to image the entire Z-plane through an optical microscope without sectioning the tissue. To image the intact maize root, we utilized x-ray microscope (XRM) imaging, which captures the maize root cell file throughout the radial axis for control and Pb-treatment. Similar to Arabidopsis root cell type, we observed the angular epidermal, not inner, cell file for maize after Pb-treatment (Figure 4A, Supplemental movies 3-6). We quantified the angle of epidermal and stele cells and measured the deviation from the root axis for maize. The quantification showed that Pb-treatment causes twisting only in the epidermal, not inner, cell layers of maize (Figure 4C). Altogether, our cellular imaging experiments suggest that Pb-induced twisting is caused by the outermost or epidermal cell layer in both Arabidopsis and maize.

### Lead (Pb) reorients microtubules in the root epidermis

Pb-induced right-handed root twisting is reminiscent of previously identified root twisting mutants, where angular microtubule orientation was observed (11, 21). To understand how epidermal cell files twist in the presence of Pb, we utilized microtubule binding domain (MBD) tagged lines to survey the microtubule orientation after Pb treatment. We transferred 3-days-old GFP-MBD seedlings to control and Pb-containing plates and imaged them after 2 days of incubation (Figure 5A). Under control conditions, the majority of microtubules are transversely oriented (Figure 5A). In contrast, microtubules form an angular orientation in the epidermal cells with Pb treatment (Figure 5A). We measured the deviation of microtubule filaments from the right angle, which happens under control condition, and found that the microtubule filament angle uniformly deviated compared to control after Pb treatment (Figure 5B). This experiment helped us to pinpoint that microtubules in the epidermal cell file are associated with overall right-handed root twisting after Pb treatment.

**Figure 5:**
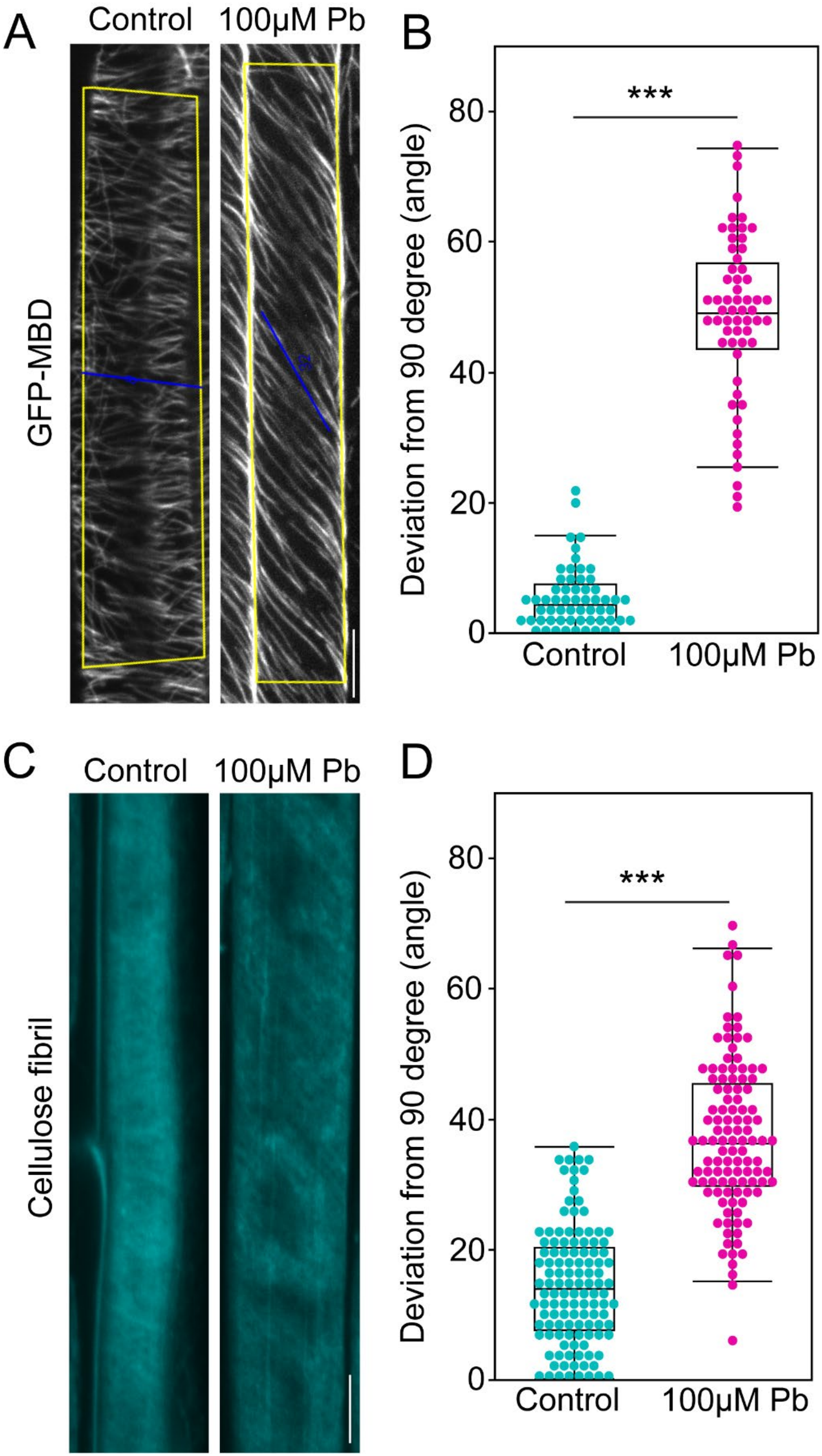
Lead (Pb) reorients microtubule and cell wall orientation in the epidermal cell of root. (A) 3-days-old Arabidopsis GFP-MBD seedlings were transferred to control (without Pb) and 100µm Pb. Seedlings were incubated for 2 days and imaged using the confocal microscope. The yellow box indicates the cell area and the blue line suggests the mean direction of the microtubule of the corresponding cell. Scale bar = 10µm. (B) Quantification of microtubule angle from (A). (A) 3-days-old Arabidopsis seedlings were transferred to control (without Pb) and 100µm Pb. Seedlings were incubated for 2 days, stained with Direct Red 23, and imaged using the confocal microscope. The yellow box indicates the cell area and the blue line suggests the mean direction of the microtubule of the corresponding cell. Scale bar = 10µm. (D) Quantification of cellulose microfibril angle from (C). Box plots show median values (center line), 25th to 75th interquartile range (box) and 1.5*interquartile range (whiskers). Asterisks represent the statistical significance between the means for each treatment. NS (not significant), *P < 0.05, **P < 0.01, and ***P < 0.001.

Previous studies suggest that microtubule filaments deliver the cell wall materials, primarily cellulose, during the formation of cell walls (46). We further investigated whether angular microtubules cause angular deposition of cellulose fibrils in epidermal cells. To test this question, we transferred 3-days-old Col-0 seedlings to control and Pb-containing plates and imaged them after 2 days of incubation (Figure 5C). We utilized Direct Red 23 staining to visualize the cellulose fibril and further took advantage of deconvolution to quantify the angle of cellulose fibrils. Similar to microtubule angle (Figure 5A), we observed a significant angular deviation of cellulose fibril after Pb treatment (Figure 5D). Although the microtubule angle and cellulose fibril experiments were performed separately, the degree of deviation from the right angle remains correlative (Figure 5). Together, these experiments provide evidence that Pb is associated with microtubule twisting and cellulose fibril twisting in the epidermal cells, which eventually induce the right-handed twisting of the entire root.

### Genetic and cell-type specific regulations of Lead (Pb)-induced root twisting

Our series of experiments on Pb-induced root twisting primarily pin pointed to the epidermal cell type. To further validate the importance of epidermal cells controlling right-handed twisting of the root, we took a reverse genetic approach. We took advantage of two glycosyltransferase mutants required for epidermal cell adhesion, *quasimodo1-1* (*qua1-1*) (47) and *qua2-1* (48), to test the role of epidermal cell file during Pb-induced right-handed root twisting (Figure 6). To test this, we transferred 3-days-old Col-0, *qua1-1*, and *qua2-1* seedlings to control and Pb-containing plates and imaged them after 2 days of incubation (Figure 6A). Interestingly, we did not observe any prominent right-handed root twisting for *qua1-1* and *qua2-1* seedlings compared to Col-0 after 2 days of incubation in Pb-containing plates (Figure 6A). The observation is further strengthened by the quantification of root angle (Figure 6B). Altogether, this experiment suggests that an intact epidermal cell layer is required for Pb-induced root twisting.

**Figure 6:**
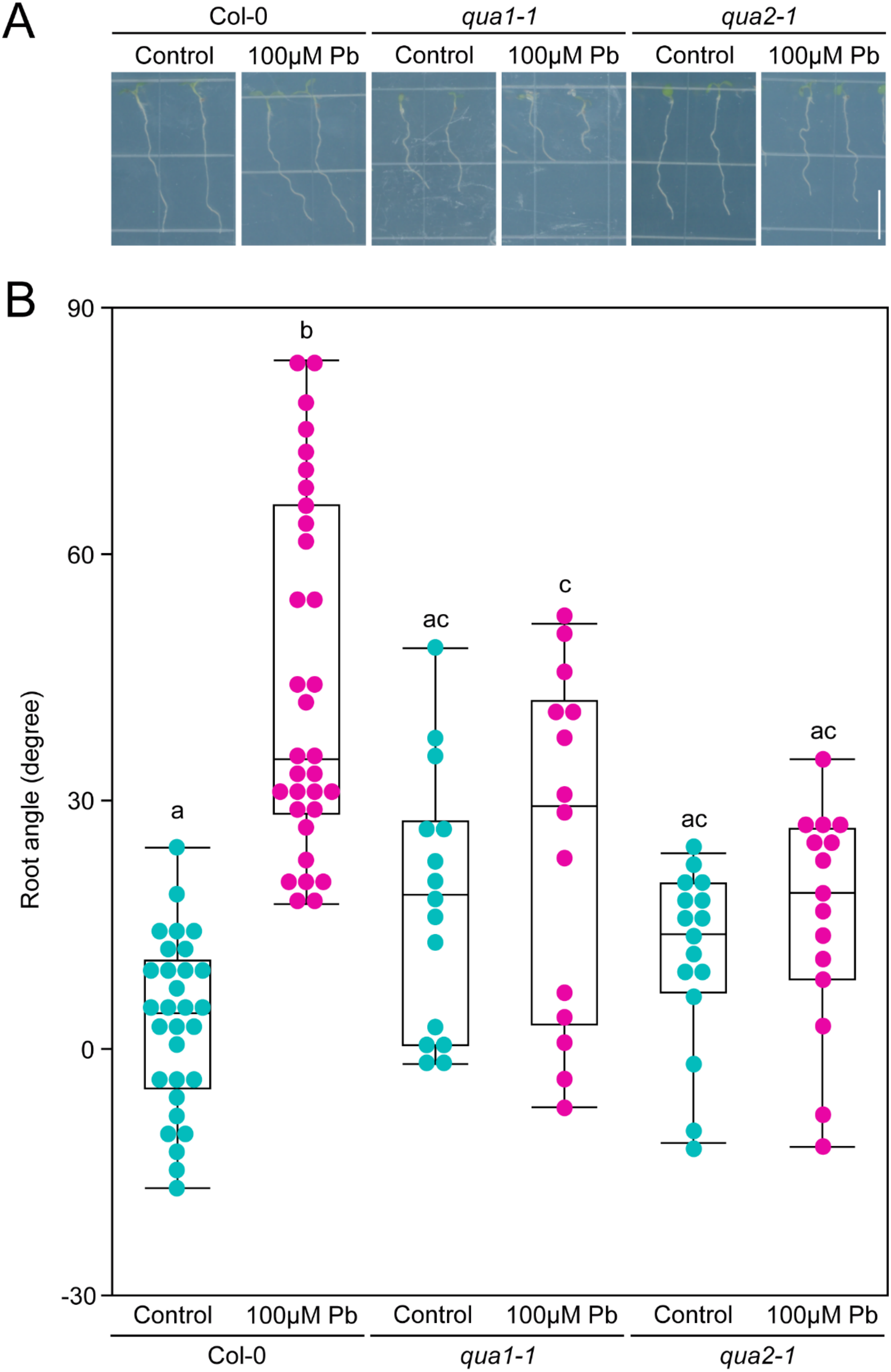
Genetic and cell-type specific regulations of Lead (Pb)-induced root twisting. (A) 3-days-old Col-0, *qua1-1*, and *qua2-1* seedlings were transferred to control (without Pb) and 100µm Pb. Seedlings were incubated for 2 days and imaged. Scale bar = 10mm. (B) Quantification of primary root angle (degree) from (A). Box plots show median values (center line), 25th to 75th interquartile range (box) and 1.5*interquartile range (whiskers). Statistical test is performed based on Tukey’s Honest test. Groups labeled with the same letter are not statistically different from each other (alpha = 0.05).

Within the epidermal cell file, we observed that the angular microtubule orientation causes the root twisting (Figure 5A). A series of microtubules, including alpha and beta subunits, associated mutants had been identified for right and left-handed root twisting phenotypes (11, 13). Among these mutants, *spiral1* (*spr1*) (which encodes the plant-specific microtubule plus-end tracking protein) mutant has left-handed root twisting (14, 16, 49) and epidermal cell type specific complementation of *spr1* is sufficient to revert the twisted root phenotype (22). We investigated the *SPR1*-dependent epidermis-specific mechanism in Pb-induced twisting. To answer this question, we transferred 3-days-old Col-0, *spr1-6*, *proSHR::SPR1-GFP* (stele-specific), *proSCR::SPR1-GFP* (endodermis-specific), *proPEP::SPR1-GFP* (cortex-specific), and *proWER::SPR1-GFP* (epidermis-specific) seedlings to control and Pb-containing plates and observed them after 2 days of incubation (Figure 7A). Mutant *spr1-6* and cell-type specific non-complemented lines (*spr1-6*, *proSHR::SPR1-GFP*, *proSCR::SPR1-GFP*, and *proPEP::SPR1-GFP*) demonstrated similar root twisting in both control and Pb-treated conditions (Figure 7A and 7B).

**Figure 7:**
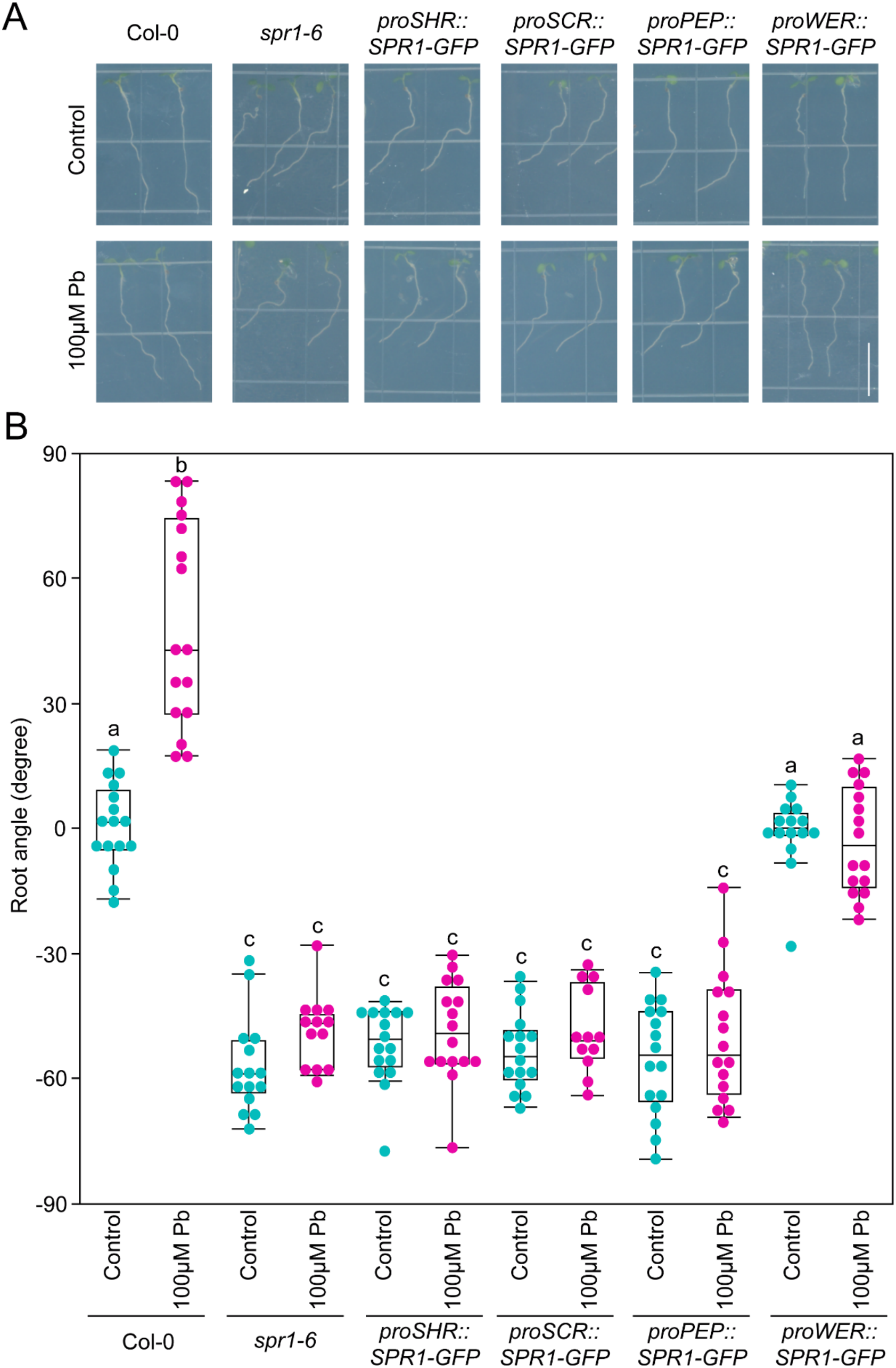
Lead (Pb)-induced twisting acts in SPR1-independent manner. (A) 3-days-old Col-0, *spr1-6*, *proSHR::SPR1-GFP*, *proSCR::SPR1-GFP*, *proPEP::SPR1-GFP*, and *proWER::SPR1-GFP* seedlings were transferred to control (without Pb) and 100µm Pb. Seedlings were incubated for 2 days and imaged. Scale bar = 10mm. (B) Quantification of primary root angle (degree) from (A). Box plots show median values (center line), 25th to 75th interquartile range (box) and 1.5*interquartile range (whiskers). Statistical test is performed based on Tukey’s Honest test. Groups labeled with the same letter are not statistically different from each other (alpha = 0.05).

Furthermore, epidermis-specific complemented line, *proWER::SPR1-GFP*, reverts the root twisting phenotype of *spr1-6* mutant, but demonstrates a straight root phenotype in both control and Pb-treated conditions (Figure 7A and 7B). This indicates that epidermis specific *SPR1* expression is insufficient to rescue Pb-induced right-handed twisting. We further tracked the *proWER::SPR1-GFP* for a longer period of time in the presence of Pb. We found that Pb causes right-handed twisting at an earlier time point, within 24h of incubation (Supplemental Figure 8). But, the right-handed twisting is not persistent, unlike Col-0, over the next 3 days of incubation (Supplemental Figure 8).

Overall, these results highlight that Pb causes right-handed root twisting through the alteration of epidermal cell specific microtubule orientation (Figure 8), but epidermis-specific SPR1 expression in *spr1-3* mutant background is not sufficient for Pb-mediated root twisting.

**Figure 8:**
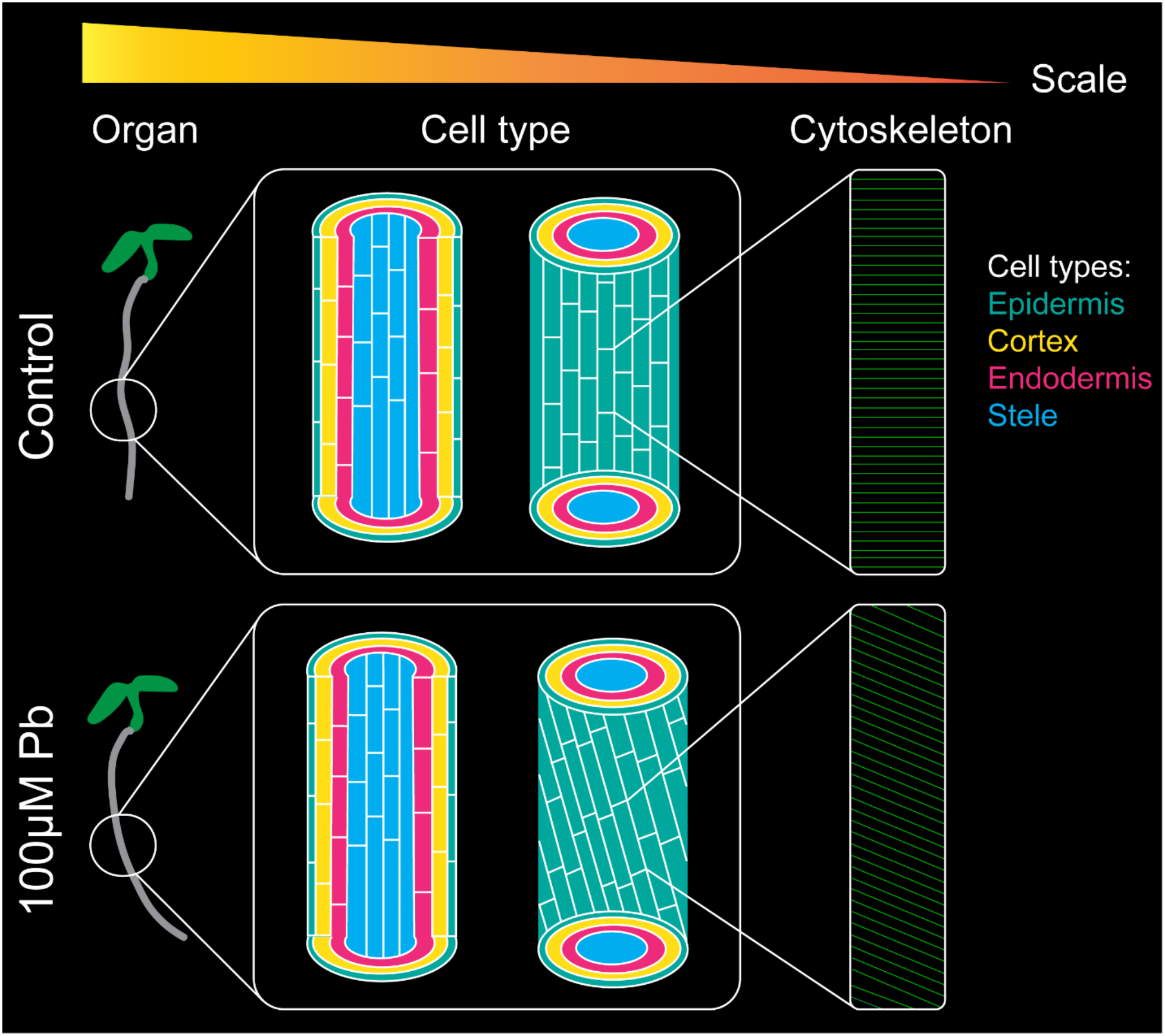
Graphical abstract of the Lead (Pb)-induced root twisting. Root twisting across the scale (organ to cell type to cytoskeleton) in control and 100µm Pb treated conditions. Cell types (epidermis, cortex, endodermis, and stele) are highlighted in distinct colors. Microtubules are highlighted in green.

## Discussion

The root is a highly adaptive organ and the adaptability is manifested through waving, coiling, and skewing phenotypes (32). These adaptive root phenotypes were leveraged to identify genetic mutants responsible for waving, coiling, and skewing phenomenon (50, 51). Additionally, the variation of primary root angle within natural variations of Arabidopsis ecotypes (51) further strengthen the idea that root angle or twisting rely on, genetic, adaptive, or a combination of both factors. The genetic and adaptive regulations of organ twisting are observed beyond the root (52–54). In recent years, root halotropism is demonstrated to be mediated through root twisting and microtubule reorientation (55). Another recent study highlights that phosphate promotes left-handed root twisting via reorienting microtubule arrays (56). It is unknown till date whether plant roots have such adaptive response in the presence of toxic metals. In this study, we reported that toxic metals, specifically Pb, causes severe right-handed root twisting.

Molecular origins of twisting in organisms are often identified as cytoskeleton or cytoskeleton related proteins, such as myosin in Drosophila (3, 4), formin in snail and frog (2), or tubulin in plants (11). Interestingly, non-cytoskeleton based mechanisms also govern the twisted growth. For instance, the *sku5* mutant has right-handed root twisting (57), *rhm1* mutant causes left-handed twisting of petals (58), and the *twt1* mutant demonstrates twisted growth in a wide range of organs, including root, leaf, stamen, pistils, and siliques (18). Although cellulose fibrils typically align with the cortical microtubule (59), *mor1-1* mutants twist at restrictive temperature without altering the transverse cellulose fibril orientation (60, 61). In the case of Pb-induced twisting, the re-orientation of cortical microtubules correlates with the cellulose fibril orientation (Figure 5). Similar to Pb-induced twisting, halotropism also causes microtubule re-orientation as it aligns with cellulose microfibrils, visualized by CESA3-GFP (55). Cellulose fibril orientation has not been reported for phosphotropism (56). It is a possibility that Pb, salt, and phosphate alters microtubule orientation and the cellulose microfibrils change their orientation as result of the altered microtubule orientation.

The molecular origin of twisted root growth acts in a cell-type specific manner. For instance, epidermis-specific expression of *SPR1* is sufficient to complement the *spr1* left-handed twisted root phenotype (22). In our study, we also observed that the twisting of a single cell layer, epidermis, by Pb causes the twisting of the entire root. Interestingly, the epidermis-specific expression of *SPR1* in a *spr1* mutant was insufficient to complement the Pb induced right-handed twisting as this line did not twist at all in the presence of Pb. This must indicate that SPR1 functions in additional cell layers to allow right-handed root twisting in the presence of Pb. These observations highlight the importance of studying a developmental process from macroscopic to microscopic levels (organ to cell type to cytoskeleton). We currently lack an understanding of cell type specific twisting for halotropism and phosphotropism (55, 56). By investigating the epidermis-mediated root twisting in maize opens the avenue to explore other crop root systems. Because many grass roots contain multiple cortical cell layers (45, 62, 63) this can serve as an ideal model system to understand the influence of a single epidermal layer to cause whole root twisting and allow engineering crop species for bio-remediation efforts.

Halotropism causes root twisting in a temporal manner (55) and phosphotropism induces root twisting in a concentration-dependent manner (56). In the case of Pb, the root twisting is consistent over the period of time (Figure 1C), but concentration-dependent mechanism is difficult to test as higher Pb concentration inhibits the primary root growth dramatically (64). Twisting (a form of chirality) is observed across the tree of life and Pb is a prominent toxic metal present in soil, water, and air; it will be an interesting future study to understand whether Pb causes similar type of twisting across the scale in other organs exposed to Pb.

## Materials and Methods

### Plant materials

Columbia-0 (Col-0) and B73 were used as the wild types for Arabidopsis and maize, respectively. Microtubule marker line GFP-MBD (Stock no. CS73968) was obtained from ABRC (https://abrc.osu.edu/). LTI6b-GFP (65) seeds were provided by Abidur Rahman’s lab (Iwate University). Stephanie Robert’s lab (Swedish University of Agricultural Sciences) provided *qua2-1* (48) mutant seeds. Ram Dixit’s lab (Washington University in St. Louis) generously shared the seeds of *qua1-1* (47), *spr1-6* (22), *proSHR::SPR1-GFP* (22), *proSCR::SPR1-GFP* (22), *proPEP::SPR1-GFP* (22), and *proWER::SPR1-GFP* (22).

### Plant growth conditions

Arabidopsis seeds were surface sterilized with 1mL 70% ethanol for 10 minutes, washed twice with 1mL autoclaved ultrapure water inside the laminar flow hood, and placed on the surface of ½ Murashige and Skoog (MS) media (BioWorld; Cat.# 30630058) containing 1% sucrose (BioWorld; Irving, TX) and 1% agar (BioWorld) in square petri dishes (Simport; Bernard-Pilon Beloeil, Canada). Plate openings were sealed with ½ inch thick micropore tape (Amazon; Seattle, WA), covered with aluminum foil, and kept at 4°C for 2 days. After 2 days, plates were placed vertically under constant light conditions at 22°C (25, 66).

B73 maize seeds were treated with 10% bleach for 10 mins and rinsed five times. Seeds were then transferred to petri dishes with germination paper with water and placed in an incubator in the dark at 29 °C for two days. After 48 hrs., germinated seedlings were transferred to plates with 2% agar (Becton Dickinson, Franklin Lakes, NJ; Cat. no. DF0812-07-1) and with or without toxic metal treatment. Plates were imaged at the specified time point using a flatbed scanner.

### Chemical treatment

Lead (II) nitrate (Sigma-Aldrich St. Louis, MO; Cat. no. 10099-74-8) and Sodium (meta)arsinate (Sigma-Aldrich St. Louis, MO; Cat. no. 7784-46-5) were dissolved in water to prepare the stock solution. For treating seedlings, mentioned final concentration was obtained by mixing with ½ Murashige and Skoog (MS) media.

### Microscopy

Epidermal and inner cell length was observed using a 20x objective lens attached with a Leica DM 2000 LED compound microscope setup and the images were taken by Leica MC170 HD camera attached with the Leica DM 2000 LED.

Live cell imaging of Arabidopsis LTI6b-GFP and propidium iodide (PI) was performed using a Nikon (Minato City, Japan) Ti-E-PFS inverted spinning-disk confocal microscope equipped with a 20× objective. The system is outfitted with a Yokogawa (Musashino, Japan) CSU-X1 spinning disk unit, a self-contained 4-line laser module (excitation at 405, 488, 561, and 640 nm), and Andor (Belfast, Northern Ireland) iXon 897 EMCCD camera. 488nm and 561nm excitations were used for GFP and PI, respectively. Fluorescent images were acquired using the Nikon NIS-Elements software and processed using ImageJ software (imagej.nih.gov/ij/) (67).

Imaging of GFP-MBD and Direct Red 23 was performed using an Olympus (Evident; Shinjuku, Japan) IXplore SpinSR system, equipped with an inverted IX83 microscope (Evident), a CSUW1-Sora spinning disk confocal unit (Yokogawa) and a Hamamatsu (Shizuoka, Japan) ORCA Fusion BT camera. Fluorescence images were obtained with a 20x or 63x (oil) objective (UPLXAPO 20X/0.8NA). Fluorescence confocal images were acquired using software cellSens (Evident).

### Microtubule and cellulose fibril angle measurement

Microtubule angle was analyzed using ImageJ/Fiji (67) with the help of FibrilTool add-on (68). FibrilTool was used to generate a representative line (average) of microtubule direction in single cells. The line was then measured using the ImageJ/Fiji angle analysis tool, using the base of the cell as reference. The measured angle was then transformed as the absolute value of the difference from 90°. For cellulose fibril analysis, the 3D deconvolution (Richardson-Lucy) was applied using DeconvolutionLab2 (69) first and 10 cellulose fibril angles were measured using the base of the cell as a reference and averaged for the whole cell.

### XRM imaging

B73 maize seeds were treated with 10% bleach for 10 mins and rinsed five times. Seeds were then transferred to petri dishes with germination paper with water and placed in an incubator in the dark at 29 °C for two days. After 48 hrs., germinated seedlings were transferred to plates with 2% agar (Becton Dickinson, Franklin Lakes, NJ; Cat. no. DF0812-07-1) and with or without 200µM lead (II) nitrate (Sigma-Aldrich St. Louis, MO; Cat. no. 10099-74-8). After another 48 hrs., maize root tips for X-ray microscopy (XRM) were fixed in 70% ethanol in 20mL glass vials, then transferred to a contrast agent, 2% (w/v) phosphotungstic acid in 70% ethanol (ePTA). Samples incubated at room temperature in ePTA for a minimum of 21 days, with two exchanges for fresh ePTA. For XRM imaging, root tips were rinsed in ddH2O for 15 minutes, then transferred into 2% (w/v) molten agarose in a 500μm flat-topped microfuge tube. After the agarose solidified, the tube was affixed to a wooden applicator stick using two-stage epoxy gel, then mounted on the XRM sample holder for imaging. Imaging was done using the 4X objective lens on a ZEISS Xradia 520 Versa XRM using the following conditions: 50kV, 4W, 80μA; sample was positioned 18mm from the X-ray source and 25mm from the objective lens; 4501 projections were collected at an exposure of 4.5 seconds and binning set to 1, yielding a 9 hour scan at a calculated voxel resolution of 1.4μm. Scan data were reconstructed into a 3D volume using ZEISS Reconstructor software, and exported as 16-bit TIFF stacks for analysis as described.

### Statistical analysis

The raw data for each quantification was imported to statistical software JMP (Cary, NC) Pro18 for generating graphs and performing statistical tests.

## Acknowledgments

The authors thank Ram Dixit (Washington University in St. Louis), Stephanie Robert (Swedish University of Agricultural Sciences), and Abidur Rahman (Iwate University) for sharing the seeds. Authors are grateful to Miki Fujita and EunKyoung Lee of UBC Bioimaging Facility (RRID: SCR_021304) for their kind support. X-ray microscopy was done by Keith Duncan of the Advanced Bioimaging Laboratory at the Donald Danforth Plant Science Center.

## Author Contributions

M.A.A., N.B.B., and E.E.S. adopted the project and idea and supervised. J.Z., S.M., O.S.H., G.D., N.B.B., and M.A.A. performed the experiments and analyzed the data. M.A.A., N.B.B., and E.E.S. wrote the manuscript. All authors agreed to the final version of the manuscript.

---

**Supplemental Movie 1.** Lead (Pb) causes primary root twisting in Arabidopsis.

3-days-old Arabidopsis seedlings were transferred to control (without Pb) and 100µm Pb. The day of seedling transfer is considered as Day 0 and observed for consecutive 5 days (Day 1 Day 5) for primary root angle and root length.

**Supplemental Movie 2:** Lead (Pb)-induced root twisting is an adaptive response of root.

4-days-old Arabidopsis seedlings were transferred to plates, where the top half of the vertical agar plate contains media without toxic metal, Pb; and the bottom part contains 100µm Pb. Arabidopsis seedlings were transferred to the top part of the plate and observed for 4 days while it grew towards the bottom part of the plate.

**Supplemental Movie 3:** 3D reconstruction of XRM imaging of maize root (longitudinal axis) grown in control conditions.

**Supplemental Movie 4:** 3D reconstruction of XRM imaging of maize root (longitudinal axis) grown in presence of 100µm Pb.

**Supplemental Movie 5:** 3D reconstruction of XRM imaging of maize root (radial axis) grown in control conditions.

**Supplemental Movie 6:** 3D reconstruction of XRM imaging of maize root (radial axis) grown in presence of 100µm Pb.

**Supplemental Figure 1.**
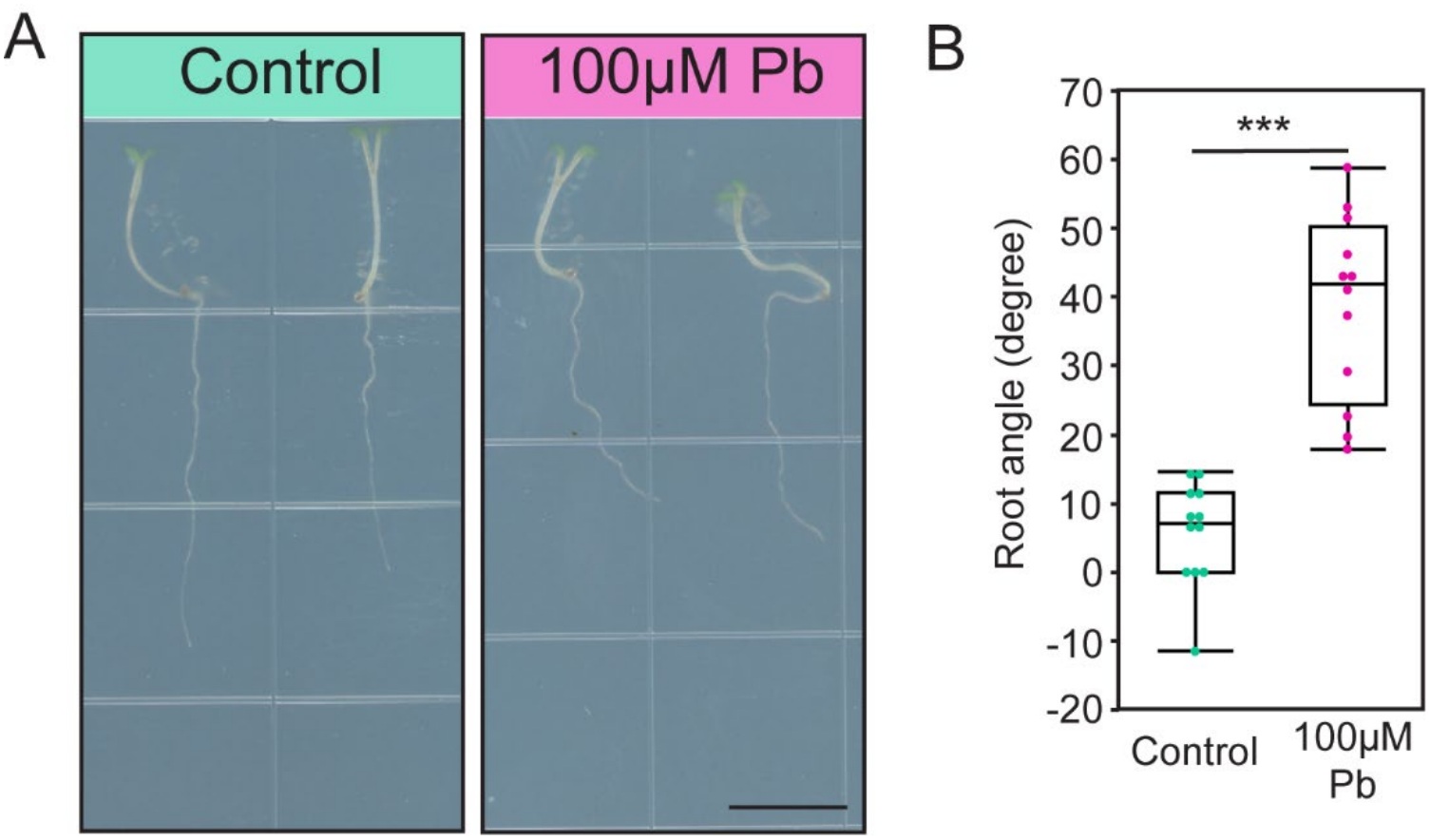
Lead (Pb) causes primary root twisting in the dark. (A) 3-days-old Arabidopsis seedlings were transferred to control (without Pb) and 100µm Pb. The seedlings were incubated in the dark for 2 days. Scale bar = 10mm. (B) Quantification of root angle (degree) measured from (A). Box plots show median values (center line), 25th to 75th interquartile range (box) and 1.5*interquartile range (whiskers) Asterisks represent the statistical significance between the means for each treatment. NS (not significant), *P < 0.05, **P < 0.01, and ***P < 0.001.

**Supplemental Figure 2.**
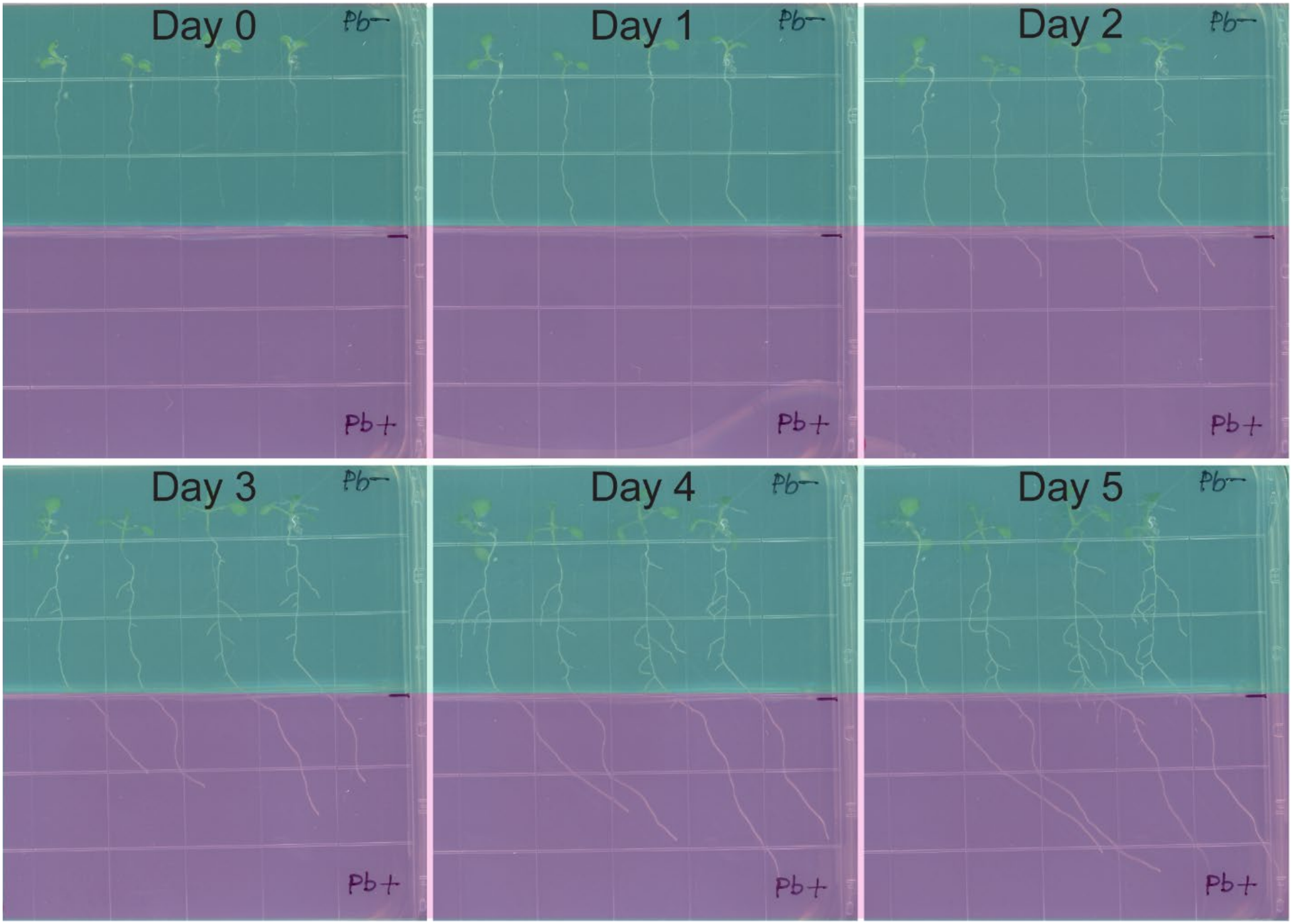
Lead (Pb)-induced root twisting is an adaptive response of root. 4-days-old Arabidopsis seedlings were transferred to plates, where the top half of the vertical agar plate contains media without toxic metal, Pb; and the bottom part contains 100µm Pb. Arabidopsis seedlings were transferred to the top part of the plate and observed for 5 days while it grew towards the bottom part of the plate.

**Supplemental Figure 3:**
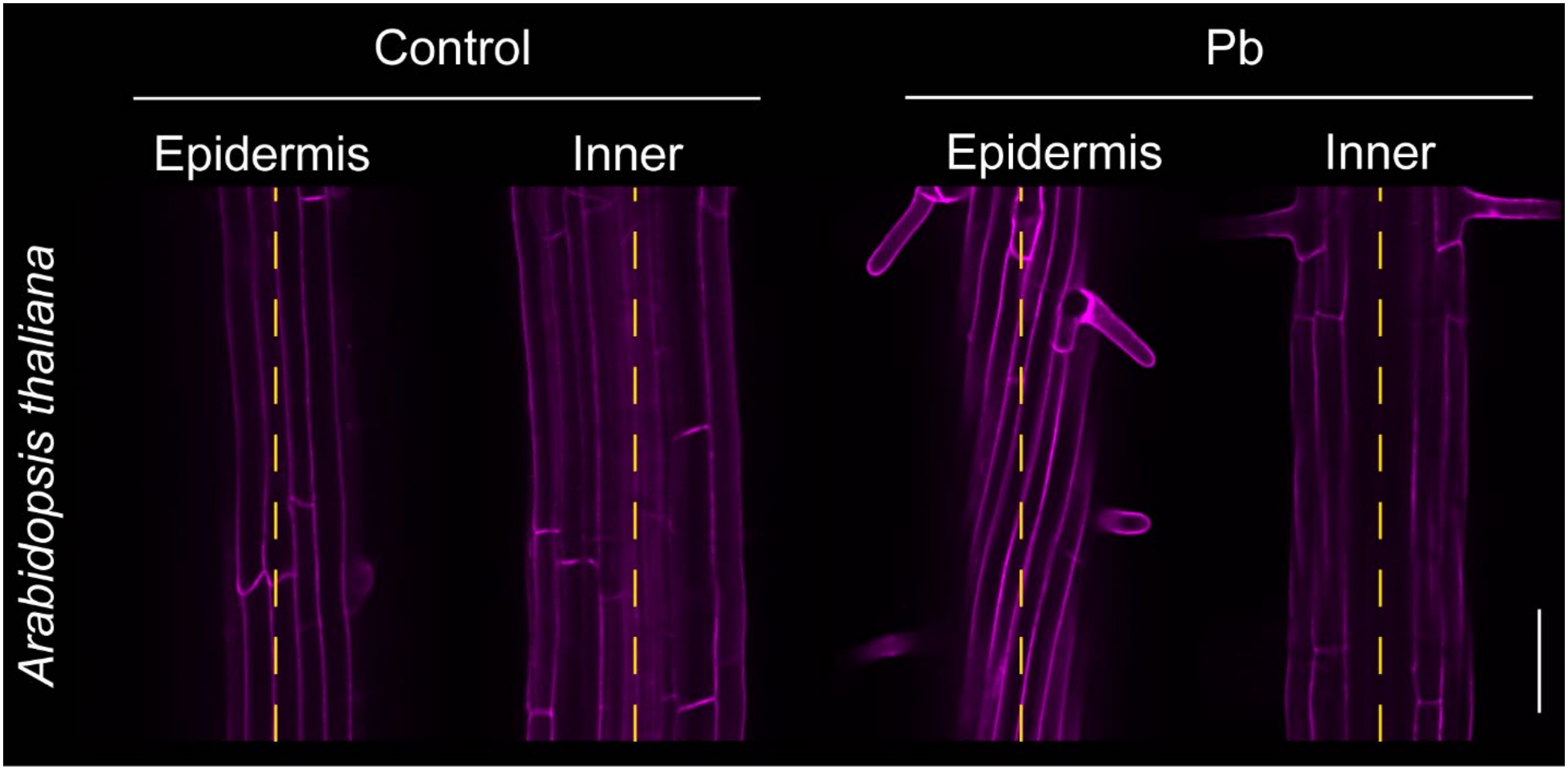
Lead (Pb) causes cell type specific twisting in the root. (A) 3-days-old Arabidopsis seedlings were transferred to control (without Pb) and 100µm Pb. Seedlings were incubated for 2 days and imaged using the confocal microscope. The epidermal and inner cell files were visualized using propidium iodide staining in control and 100µm Pb conditions. Scale bar = 100µm.

**Supplemental Figure 4:**
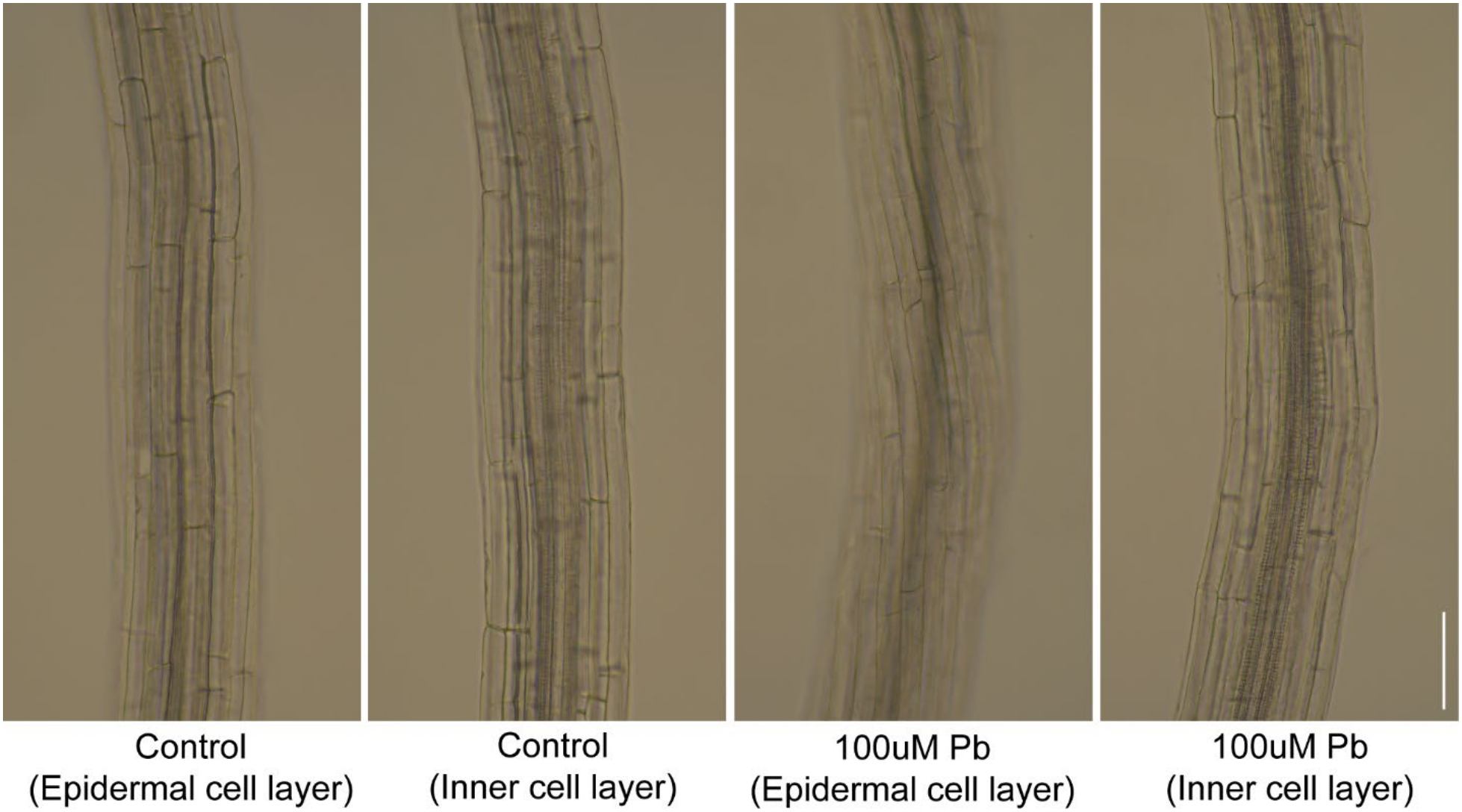
Lead (Pb) causes cell type specific twisting in the root in a light-independent manner. 3-days-old Arabidopsis seedlings were transferred to control (without Pb) and 100µm Pb and were incubated in dark for 2 days. Roots were imaged using the bright field microscope to visualize the epidermal and inner cell files. Scale bar = 100µm.

**Supplemental Figure 5:**
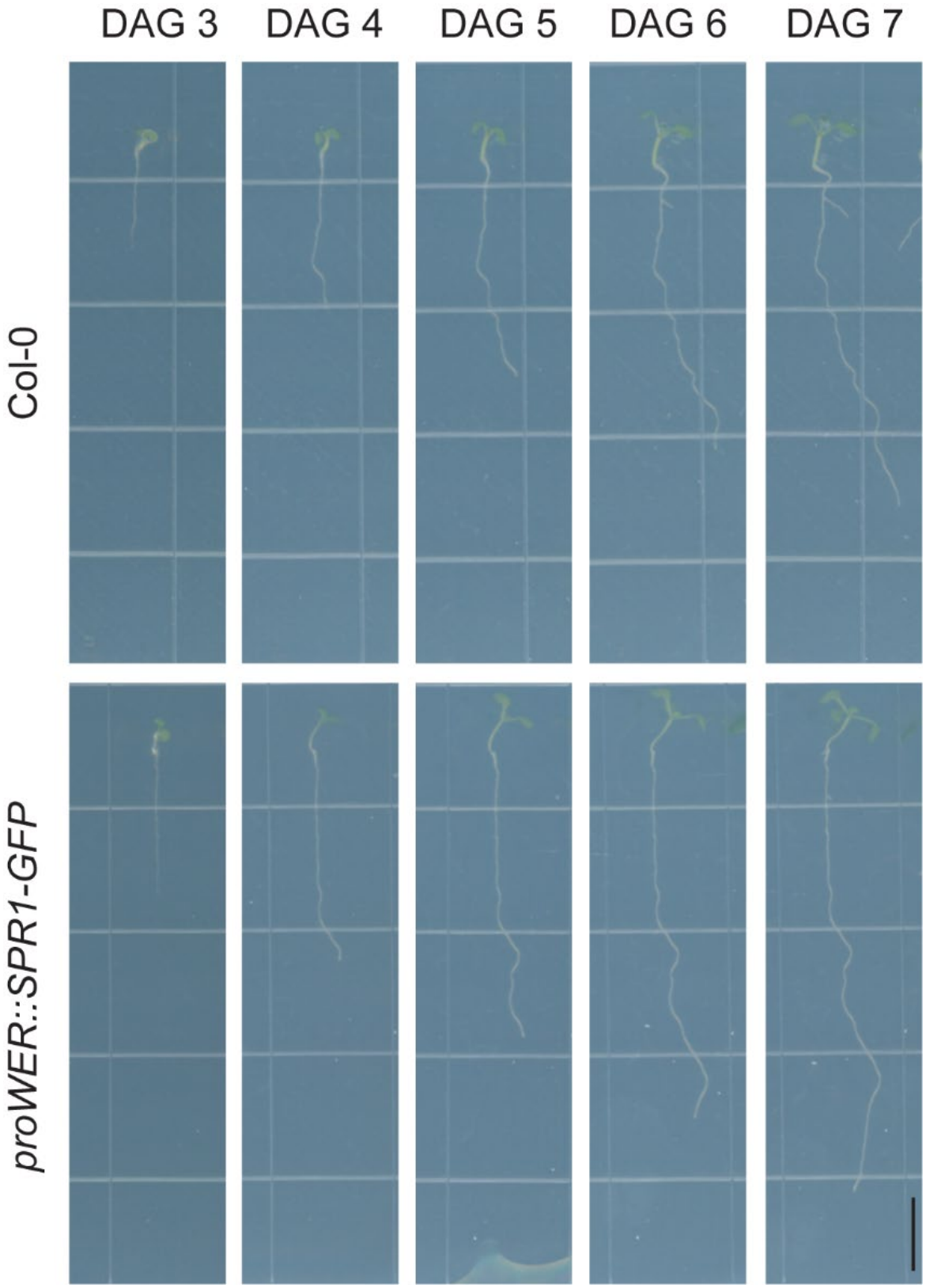
Epidermis-specific SPR1 expression is not sufficient to cause Pb-mediated right-handed twisting. 3-days-old (DAG 3) Col-0 and pWE::SPR1-GFP seedlings were transferred to 100µm Pb plates and were incubated for 4 days. Scale bar = 10mm.

