## Supplemental data for "Lead (Pb) exposure causes root epidermal-specific twisting associated with microtubule orientation"

*Corresponding author: M. Arif Ashraf ([arif.ashraf@botany.ubc.ca](mailto:arif.ashraf@botany.ubc.ca))
ORCID: 0000-0002-0879-5835

**This PDF file includes:**

Supplemental figures 1 to 5
Supplemental movies 1 to 6

**Supplemental figure and movie legends**

**Supplemental Movie 5:** 3D reconstruction of XRM imaging of maize root (radial axis) grown in control conditions.

**Supplemental Movie 6:** 3D reconstruction of XRM imaging of maize root (radial axis) grown in presence of 100µm Pb.

**Supplemental Figure 1**

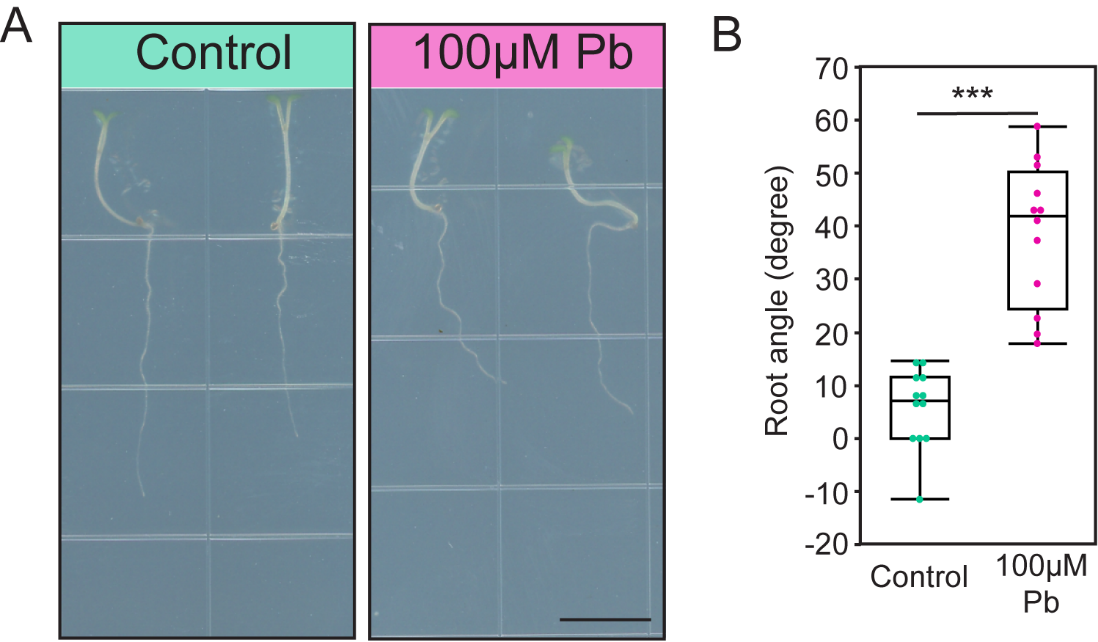

**Supplemental Figure 1.** Lead (Pb) causes primary root twisting in the dark.

(A) 3-days-old Arabidopsis seedlings were transferred to control (without Pb) and 100µm Pb. The seedlings were incubated in the dark for 2 days. Scale bar = 10mm. (B) Quantification of root angle (degree) measured from (A). Box plots show median values (center line), 25th to 75th interquartile range (box) and 1.5*interquartile range (whiskers) Asterisks represent the statistical significance between the means for each treatment. NS (not significant), *P < 0.05, **P < 0.01, and ***P < 0.001.

**Supplemental figure 2**

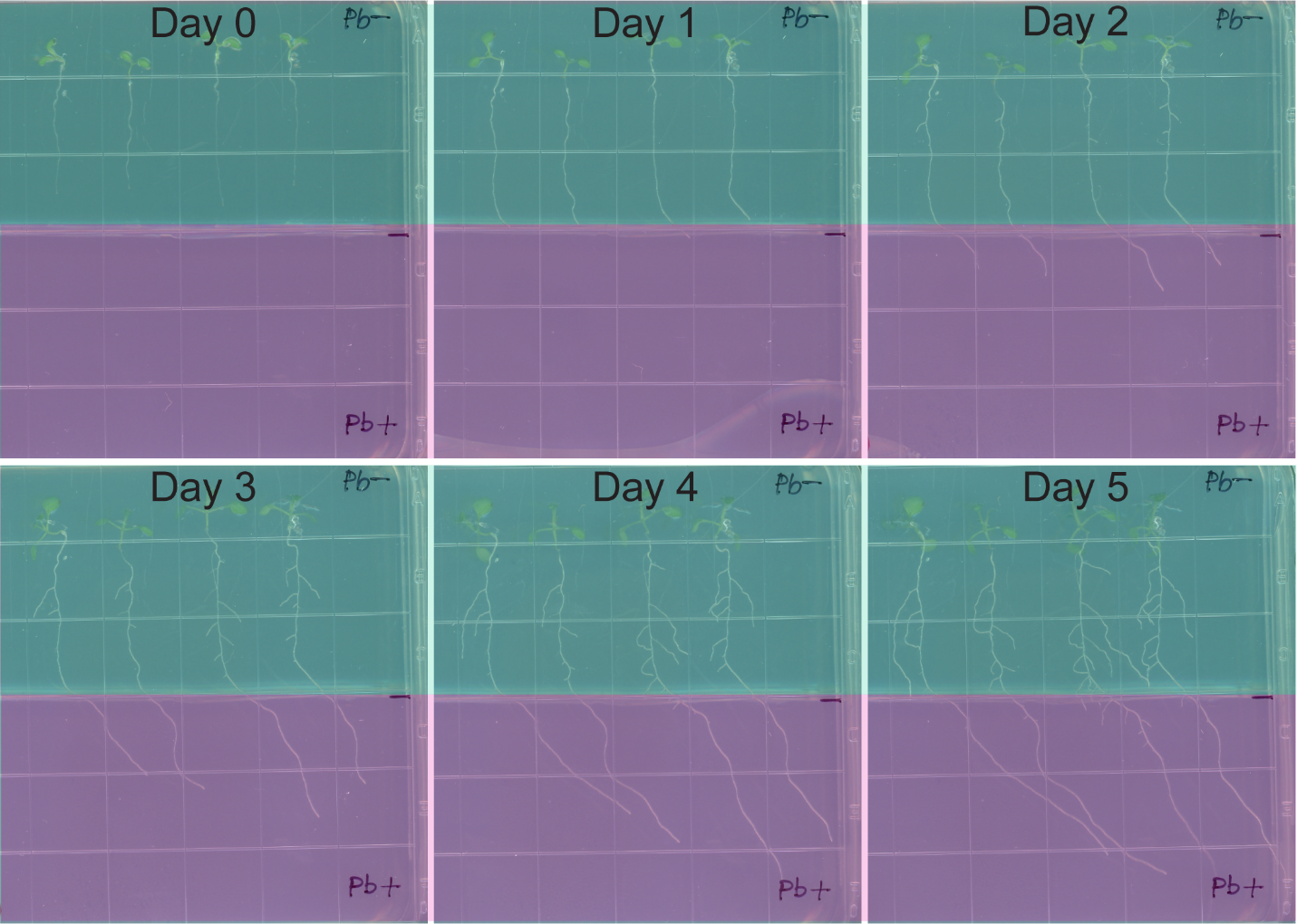

**Supplemental Figure 2.** Lead (Pb)-induced root twisting is an adaptive response of root.

4-days-old Arabidopsis seedlings were transferred to plates, where the top half of the vertical agar plate contains media without toxic metal, Pb; and the bottom part contains 100µm Pb. Arabidopsis seedlings were transferred to the top part of the plate and observed for 5 days while it grew towards the bottom part of the plate.

**Supplemental figure 3**

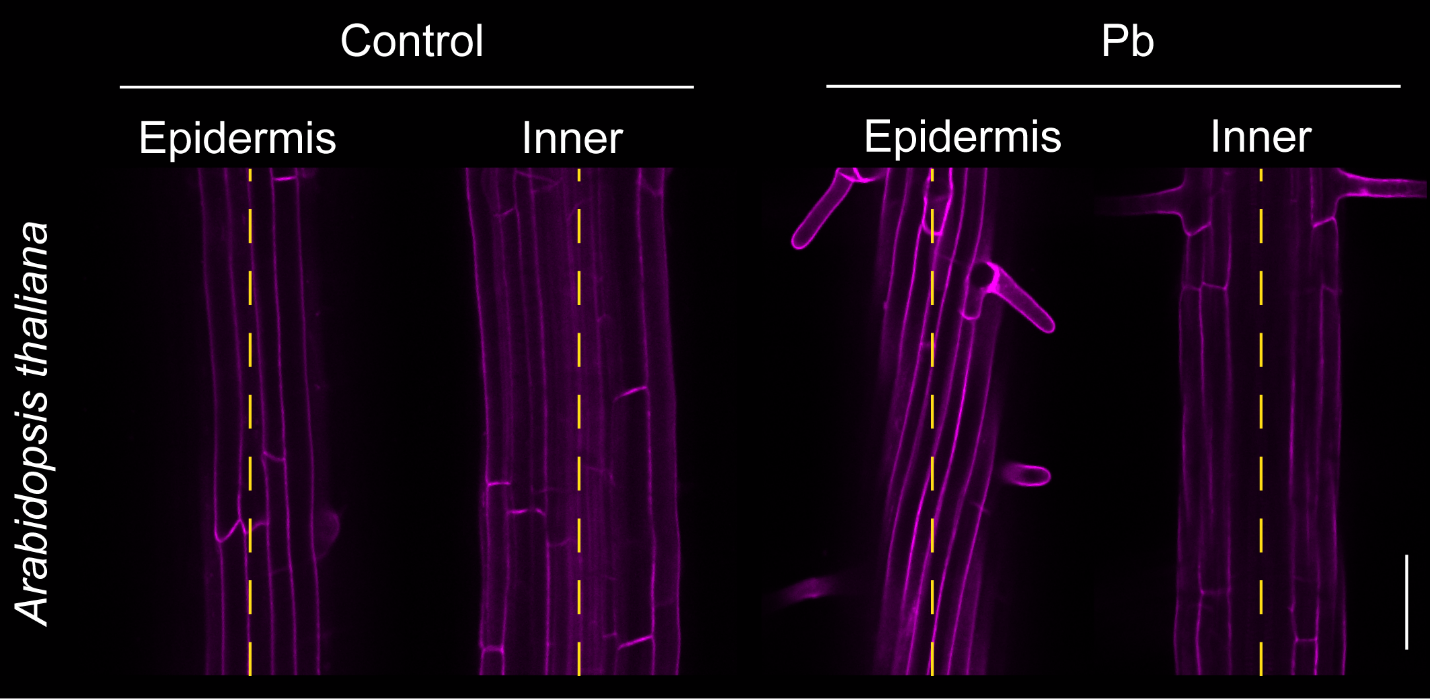

**Supplemental Figure 3:** Lead (Pb) causes cell type specific twisting in the root.

(A) 3-days-old Arabidopsis seedlings were transferred to control (without Pb) and 100µm Pb. Seedlings were incubated for 2 days and imaged using the confocal microscope. The epidermal and inner cell files were visualized using propidium iodide staining in control and 100µm Pb conditions. Scale bar = 100µm.

**Supplemental Figure 4**

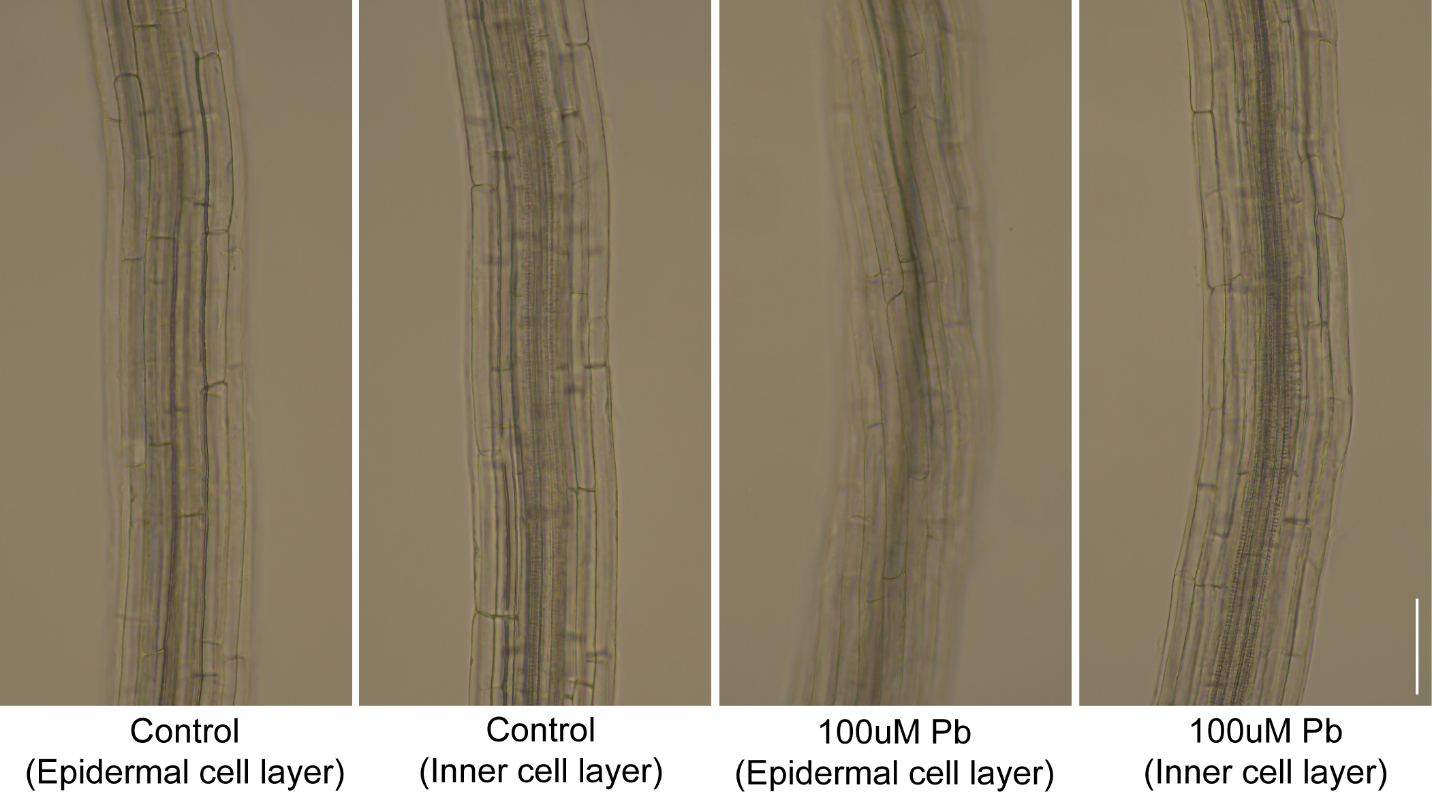

**Supplemental Figure 4:** Lead (Pb) causes cell type specific twisting in the root in a light-independent manner.

3-days-old Arabidopsis seedlings were transferred to control (without Pb) and 100µm Pb and were incubated in dark for 2 days. Roots were imaged using the bright field microscope to visualize the epidermal and inner cell files. Scale bar = 100µm.

**Supplemental figure 5**

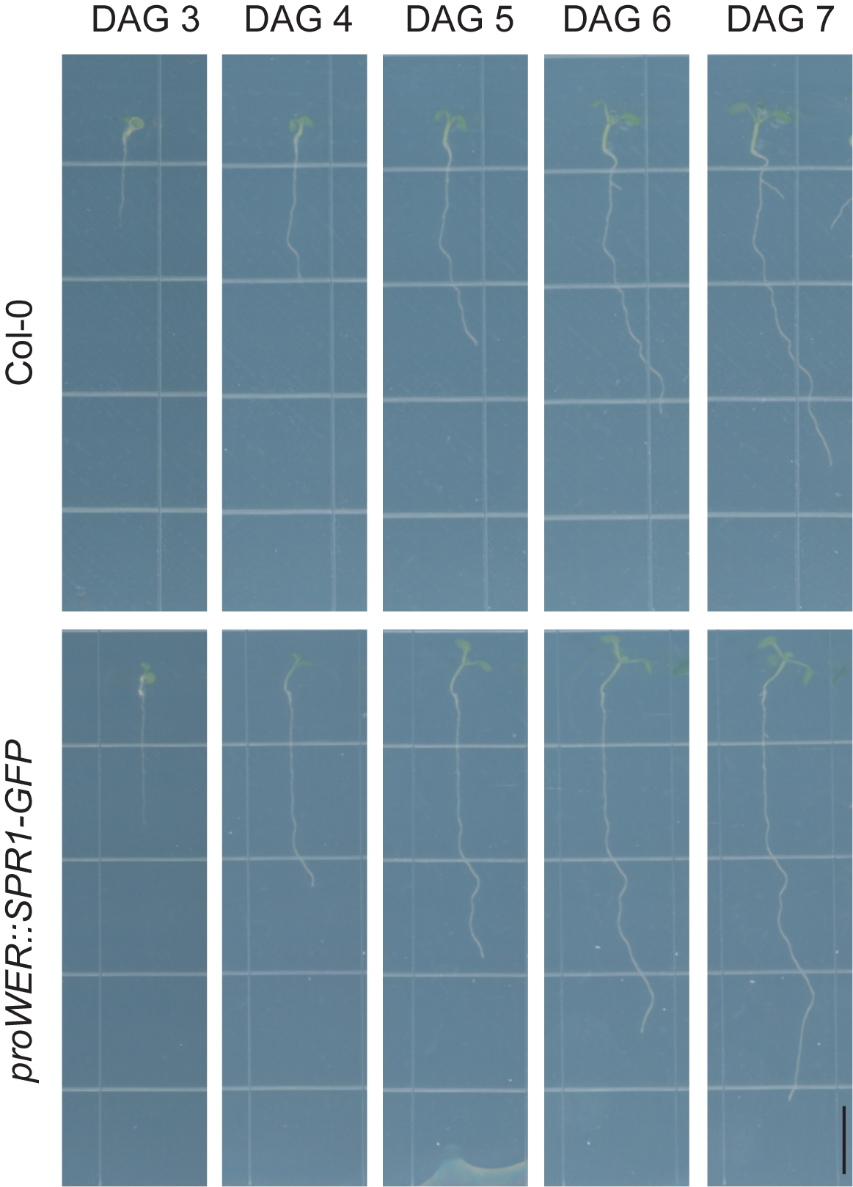

**Supplemental Figure 5:** Epidermis-specific SPR1 expression is not sufficient to cause Pb-mediated right-handed twisting.

3-days-old (DAG 3) Col-0 and pWE::SPR1-GFP seedlings were transferred to 100µm Pb plates and were incubated for 4 days. Scale bar = 10mm.
